# Isoform-specific dysregulation of gelsolin in acute myeloid leukaemia and its association with antigen-presentation and inflammatory transcriptional programmes

**DOI:** 10.64898/2026.12.23.776359

**Authors:** K David Raja, Rajiv Ranjan Kumar, Nishu Jangra, P Jayanth Kumar, Subhradip Karmakar, Ruby Dhar, Anita Chopra, Sameer Bakhshi, Ashikh Seethy, Karthikeyan Pethusamy

**Author notes:** Equal Contribution (K David Raja, Rajiv Ranjan Kumar, Nishu Jangra).

## Abstract

**Background:** Gelsolin (GSN) is a calcium-dependent actin-severing protein expressed as a cytoplasmic (cGSN) and a secreted plasma (pGSN) isoform from a single gene. Its expression pattern and associated molecular programmes in acute myeloid leukaemia (AML) remain poorly characterised, and cytoplasmic gelsolin has not been studied in AML patients.

**Methods:** cGSN and pGSN mRNA were quantified by isoform-specific RT-qPCR in bone marrow from 87 children with newly diagnosed AML and 30 control bone-marrow samples and related to risk group, baseline haematological parameters and overall survival. In the paediatric TARGET-AML bone-marrow RNA-seq cohort, patients in the highest and lowest quartiles of GSN expression were compared by limma-voom, followed by gene-set enrichment analysis, Spearman correlation, and survival and relapse analysis. Selected GSN-associated genes were examined by RT-qPCR in patient bone marrow.

**Results:** cGSN mRNA was about threefold higher and pGSN mRNA about 40-fold lower in AML than in control bone marrow. Neither isoform differed across risk groups, correlated with blast percentage, haemoglobin, platelet or leucocyte counts, or was associated with overall survival. In TARGET-AML, GSN expression was higher in AML than in healthy bone marrow and was highest in t(8;21) and inv(16) AML. Between GSN-high and GSN-low AML, 421 genes were differentially expressed (304 up, 117 down; |log2FC| > 1.5, FDR < 0.05), including LOXL3, PLD4 and IGFBP7. GSN-high AML was enriched for phagocytosis, lysosomal and neutrophil-granule programmes and, less strongly, MHC class II antigen presentation. GSN correlated positively with LOXL3, IGFBP7, GNPDA1, PLD4 and HSPB1 (ρ = 0.33–0.61), only weakly with NR4A3 (ρ = −0.15) and not with NR4A1 or SGK1. In patient bone marrow, all eight genes correlated positively with cGSN. GSN expression was not associated with overall survival or relapse.

**Conclusion:** AML shows a reciprocal, isoform-specific dysregulation of gelsolin, with cytoplasmic gelsolin up-regulated and plasma gelsolin suppressed. High GSN expression marks a mature myeloid, phagocytic transcriptional state rather than a prognostic subgroup.

## Introduction

Acute myeloid leukaemia (AML) is a clinically and biologically heterogeneous haematopoietic neoplasm arising from the clonal expansion of myeloid precursors that have acquired chromosomal rearrangements and gene mutations, leading to infiltration of the bone marrow and blood and to bone-marrow failure (1, 2). Despite advances in risk-adapted chemotherapy, targeted agents and allogeneic transplantation, the five-year overall survival of adult AML remains around 24%, and relapse and therapy resistance remain the principal causes of death (3). The global burden of AML has risen steadily over three decades (4), and in India the disease presents at a younger median age, with management constrained by the cost of therapy (5, 6). A better understanding of the molecular programmes that shape leukaemic cell behaviour and its interaction with the immune system is therefore needed to identify biomarkers and therapeutic targets.

Gelsolin (GSN) is an 82–84 kDa, calcium-dependent actin-binding protein encoded on chromosome 9 that severs, caps and nucleates actin filaments and thereby controls cytoskeletal remodelling, cell motility, phagocytosis and apoptosis (7, 8). Alternative transcription start sites and splicing of the same gene generate a cytoplasmic isoform (cGSN) and a secreted plasma isoform (pGSN) that differs by a 23–25 amino-acid N-terminal extension and a disulphide bond in domain 2 (9). Cytoplasmic gelsolin remodels the intracellular cytoskeleton, whereas plasma gelsolin scavenges actin released from damaged cells and modulates inflammatory mediators (10). Gelsolin can act as a tumour suppressor or an oncogenic protein depending on the tumour type: it suppresses the tumorigenicity of lung cancer cells and the spread of gastric cancer, and is reduced in colon cancer, whereas it contributes to the motility of pancreatic cancer cells (11–15).

Evidence in AML is limited. Over-expression of gelsolin induces differentiation of U937 promonocytic leukaemia cells through up-regulation of p21^CIP1^ (16), and low plasma gelsolin (hypogelsolinaemia) has been reported in AML patients with early sepsis (17). Because gelsolin participates in phagocytosis, immune-cell interactions and inflammatory signalling, we hypothesised that gelsolin is dysregulated in AML in an isoform-specific manner and that GSN expression is linked to immune and inflammatory transcriptional programmes.

Here, we quantified cGSN and pGSN mRNA in bone marrow from children with AML and controls, related isoform expression to clinical features and outcome, and characterised the transcriptional landscape of GSN-high versus GSN-low AML in the paediatric TARGET-AML bone-marrow cohort using differential expression, gene-set enrichment and correlation analyses. Finally, GSN-associated genes were examined in our patient cohort.

## Materials and Methods

### Patient recruitment and clinical sample collection

We retrospectively studied consecutive patients aged 18 years or younger with newly diagnosed AML who were registered at the medical oncology outpatient clinic of Dr. B.R.A. Institute Rotary Cancer Hospital, All India Institute of Medical Sciences (AIIMS), New Delhi, between July 2016 and December 2019. This cohort has been described previously (18). The study was approved by the Institute Ethics Committee (AIIMSA00962/21.03.2024). Caregivers gave informed consent, and children older than 7 years gave assent, before bone marrow was collected. Acute promyelocytic leukaemia (APL) and mixed-phenotype acute leukaemia were exclusion criteria. Bone marrow from 30 treatment-naïve patients with solid tumours (Ewing sarcoma or retinoblastoma) without marrow involvement served as control. Gelsolin expression was measured in 87 patients and the 30 controls.

Age, sex, haematological parameters, clinical features at presentation, cytogenetic and molecular findings and European LeukemiaNet (ELN) 2017 risk group (19) were recorded at baseline. All patients received intensive induction (3 + 7 or ADE) followed by three cycles of high-dose cytarabine (18 g/m² per cycle) (18); induction was repeated once if remission was not achieved. Overall survival (OS) was defined as the time from registration to death from any cause, and patients alive were censored at last follow-up.

#### Sample processing

Samples were processed as described previously (18). Briefly, mononuclear cells were isolated from bone-marrow aspirates by Ficoll-Hypaque density-gradient centrifugation (Sigma Diagnostics), total RNA was extracted with TRIzol reagent (Thermo Fisher Scientific) and reverse-transcribed to cDNA.

#### Quantitative real-time PCR

Isoform-specific primers for cGSN (targeting the cGSN-specific 5′ exons) and pGSN (targeting the exon encoding the signal peptide and plasma extension), and primers for PLD4, IGFBP7, HSPB1, GNPDA1, LOXL3, SGK1, NR4A1 and NR4A3, were designed with NCBI Primer-BLAST (Supplementary Table S2). Real-time PCR was performed on an AriaMx Real-Time PCR System (Agilent Technologies, CA, USA) with DyNAmo Flash SYBR Green (Thermo Fisher Scientific) in 10 µL reactions: 95 °C for 3 min, then 40 cycles of 95 °C for 10 s, 60 °C for 20 s and 72 °C for 20 s, followed by melt-curve analysis. 18S rRNA served as the reference gene, and relative expression was calculated by the 2^−ΔΔCt^ method relative to the mean ΔCt of the control samples. For three patients measured in two runs, the ΔCt values were averaged. The eight GSN-associated genes were measured in bone-marrow samples from a subset of patients and controls.

#### TARGET-AML transcriptomic data and preprocessing

RNA-seq gene expression of the Therapeutically Applicable Research to Generate Effective Treatments (TARGET) AML cohort (20) was obtained from the NCI Genomic Data Commons (GDC), and clinical data were taken from the TARGET clinical data files. The analysis was restricted to diagnostic bone-marrow samples from patients younger than 18 years with de novo AML other than APL (n = 1,482). Healthy bone-marrow samples from the same project (n = 70) served as controls. Only protein-coding genes were analysed. OS was available for 1,448 patients, risk group for 1,419 and cytogenetic group for 1,413. Since ELN stratification is not recorded in the TARGET clinical files, risk was analysed by Children’s Oncology Group (COG) risk group.

#### GSN stratification and differential expression

AML samples were stratified by GSN expression: samples above the 75th percentile (TPM > 95.5) were defined as GSN-high (n = 371) and those below the 25th percentile (TPM < 25.5) as GSN-low (n = 371); the middle 50% (n = 740) were excluded from the contrast. Genes with low counts were removed (edgeR filterByExpr), read counts were normalised by the trimmed mean of M-values (TMM) method (21), and differential expression (GSN-high − GSN-low) was assessed with limma-voom (22, 23), with trial protocol and library type as covariates. P values were adjusted by the Benjamini–Hochberg method, and genes with |log2 fold change| > 1.5 and adjusted p < 0.05 were considered differentially expressed genes (DEGs). Results were visualised by volcano plots and by heatmaps of protocol- and library-adjusted log2 counts per million (CPM) with hierarchical clustering of genes.

#### Functional enrichment analysis

Gene-set enrichment analysis (GSEA) was performed on all genes ranked by the limma moderated t-statistic using clusterProfiler (24) for Gene Ontology (GO) biological process, cellular component and molecular function, ReactomePA for Reactome pathways and KEGG pathways. Over-representation analysis (ORA) of up- and down-regulated DEGs was performed against the background of all tested genes. Terms with Benjamini–Hochberg FDR < 0.05 were considered significant.

#### Correlation analysis and selection of validation genes

Spearman correlation between GSN and all expressed genes (12,893 genes passing filterByExpr) was computed across the 1,482 AML samples on TMM-normalised log2 CPM values from which protocol and library effects had been removed (limma removeBatchEffect), with Benjamini–Hochberg correction. Correlation matrices were constructed for GSN with the validation genes, with the 40 up-regulated DEGs most correlated with GSN and with the 40 genes lower in GSN-high AML most negatively correlated with GSN. The eight genes for validation had been selected beforehand in an exploratory analysis of 119 adult AML peripheral-blood samples from the BeatAML cohort (25), from genes that were associated with GSN and had a plausible role in cytoskeletal, metabolic, stress-response or immune regulation: five positively associated genes (LOXL3, PLD4, GNPDA1, IGFBP7, HSPB1) and three negatively associated genes (NR4A1, NR4A3, SGK1). Their expression was compared between TARGET-AML and healthy bone marrow and measured by qPCR in patient samples.

#### Statistical analysis

Data are presented as median (interquartile range). Groups were compared with the Mann–Whitney U or Kruskal–Wallis test, and correlations were assessed with Spearman’s rank coefficient. OS was compared between high and low expression groups (median split in our cohort, top versus bottom quartile in TARGET-AML) with Kaplan–Meier curves, the log-rank test and Cox regression, including models adjusted for age and COG risk group. Relapse was compared by hazard ratio (HR), with death in remission as a competing risk (26). P values from multiple tests were adjusted by the Benjamini–Hochberg method. Outliers were removed only from the candidate-gene qPCR data (ROUT method, Q = 1%). Analyses were done in R 4.6 and GraphPad Prism 8, and a two-sided p < 0.05 was considered significant.

## Results

### Patient characteristics

The baseline characteristics of the 87 children with AML are summarised in Table 1. Clinical data were available for 86 patients: the median age was 11 years (IQR 6–15) and 53 (62%) were male. RUNX1-RUNX1T1 was detected in 36 of 69 patients tested (52%). By ELN 2017 criteria, 46 patients were classified as favourable, 17 as intermediate and 15 as adverse risk; eight could not be classified.

**Table 1.** Baseline characteristics of children with AML.

| **Characteristic** | **AML patients (n = 87)** |
|---|---|
| Age, years, median (IQR) | 11 (6–15) |
| Male / female | 53 / 33 |
| Haemoglobin, g/dL | 7.4 (6.0–8.4) |
| Total leucocyte count, ×10<sup>9</sup>/L | 23.1 (9.0–49.7) |
| Platelet count, ×10<sup>9</sup>/L | 33.5 (18.3–55.5) |
| Bone-marrow blasts, % | 66 (45–85) |
| Risk group: favourable / intermediate / adverse / not classified | 46 / 17 / 15 / 8 |
| NPM1 mutated / FLT3-ITD positive | 4 of 69 / 8 of 69 tested |
| RUNX1-RUNX1T1 / CBFB-MYH11 | 36 of 69 / 3 of 66 tested |

### Reciprocal dysregulation of gelsolin isoforms in paediatric AML

Compared with control bone marrow (n = 30), cGSN mRNA was about threefold higher in bone marrow of children with AML (n = 87; median relative expression 2.59 vs 0.90; p = 0.005), whereas pGSN mRNA was about 40-fold lower (0.017 vs 0.73; p < 0.0001; Figure 1A, B).

**Figure 1.**
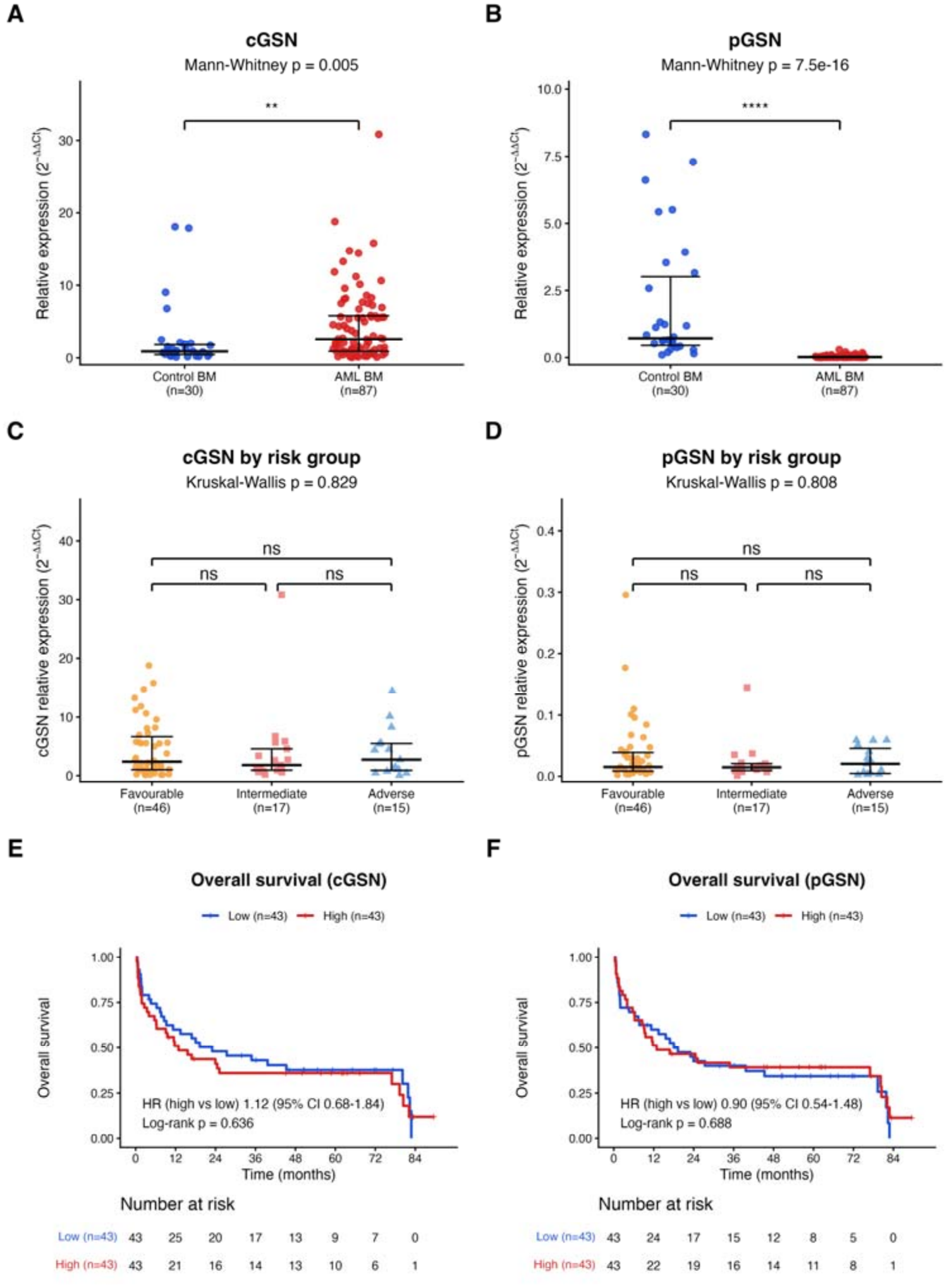
Expression of gelsolin isoforms in paediatric AML bone marrow. Relative mRNA expression (2^−ΔΔCt^, normalised to 18S rRNA and to the mean of the control samples) of (A) cytoplasmic gelsolin (cGSN) and (B) plasma gelsolin (pGSN) in control bone marrow (n = 30) and bone marrow from children with AML (n = 87). Expression of (C) cGSN and (D) pGSN across favourable (n = 46), intermediate (n = 17) and adverse (n = 15) risk groups. Kaplan–Meier overall survival by high and low (median split) expression of (E) cGSN and (F) pGSN (n = 86); hazard ratios (95% CI) and log-rank p are shown. Lines show median and interquartile range; Mann–Whitney test (A, B); Kruskal–Wallis test with pairwise Mann–Whitney tests, Benjamini–Hochberg adjusted (C, D); **p < 0.01, ****p < 0.0001; ns, not significant.

Neither cGSN nor pGSN expression differed between the favourable, intermediate and adverse risk groups (Kruskal–Wallis p = 0.83 and 0.81; Figure 1C, D). Neither isoform correlated with bone-marrow blast percentage, haemoglobin, platelet count or total leucocyte count (all p > 0.3; Supplementary Table S1). Among the 86 patients with follow-up (62 deaths), OS did not differ between high and low expression groups (median split) of cGSN (HR 1.12, 95% CI 0.68–1.84; log-rank p = 0.64) or pGSN (HR 0.90, 0.54–1.48; p = 0.69; Figure 1E, F).

### GSN expression in the TARGET-AML bone-marrow cohort

In TARGET-AML, GSN expression was higher in AML bone marrow than in healthy bone marrow, with markedly greater variability among AML samples (Figure 2A). GSN expression differed across COG risk groups, the paediatric risk classification recorded in this cohort, and was lowest in high-risk AML (Figure 2B). Differences between cytogenetic groups were larger (Figure 2C): expression was highest in AML with t(8;21), inv(16) or KMT2A rearrangement (median log2[TPM + 1] 6.44, 6.27 and 6.01) and lowest in AML with a normal karyotype (5.32).

**Figure 2.**
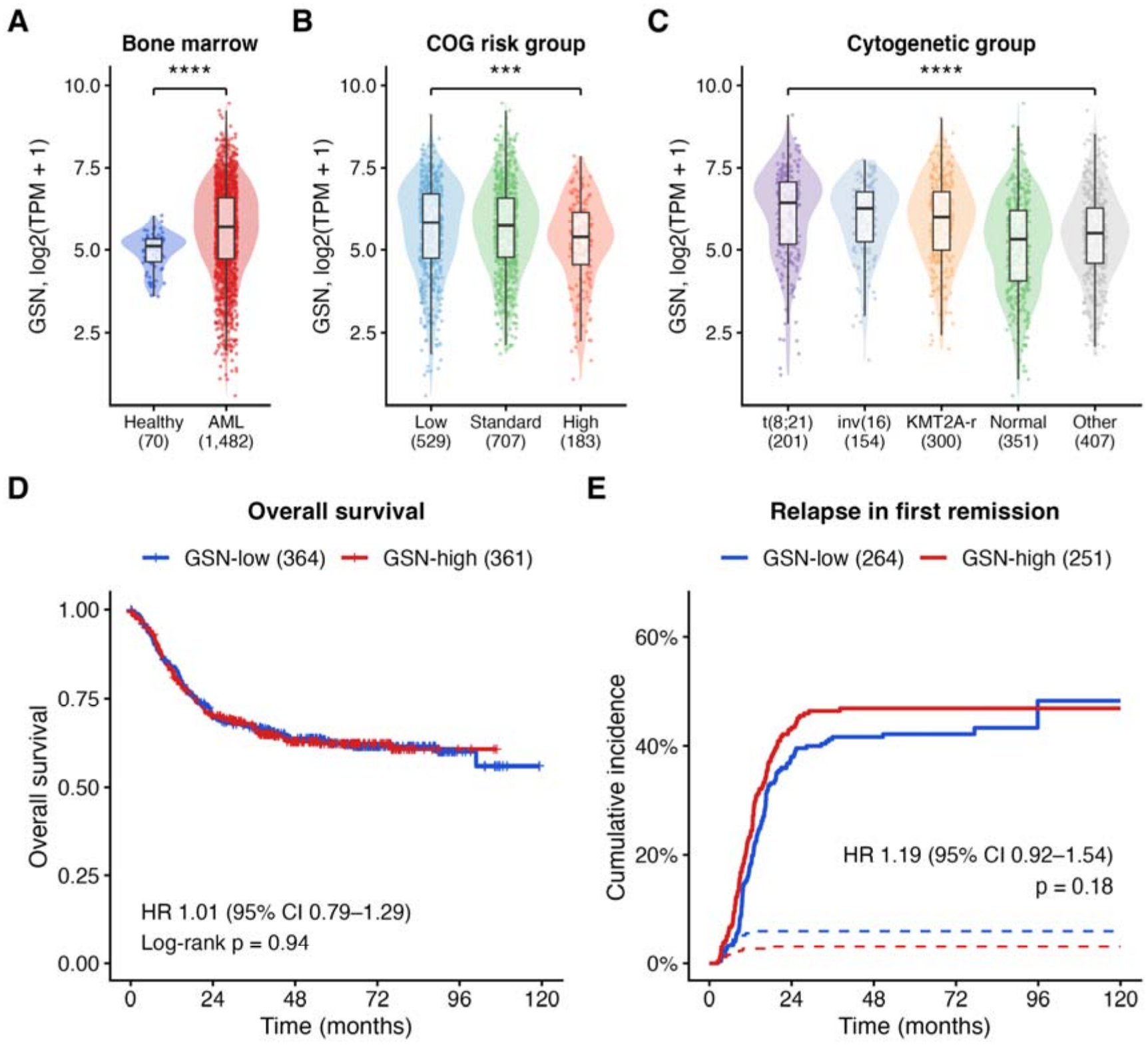
GSN expression in paediatric AML bone marrow (TARGET-AML). GSN expression in (A) healthy bone marrow and diagnostic bone marrow of paediatric de novo AML (Mann–Whitney test), (B) Children’s Oncology Group (COG) risk groups and (C) cytogenetic groups (Kruskal–Wallis test); violins show the distribution, boxes the median and interquartile range, and numbers in brackets the patients per group. (D) Kaplan–Meier overall survival in GSN-high (top quartile) and GSN-low (bottom quartile) AML, with log-rank p and Cox hazard ratio (HR). (E) Cumulative incidence of relapse (solid lines), with death in remission as a competing risk (dashed lines), in GSN-high and GSN-low patients in complete remission after induction course 1, excluding patients whose first event was recorded as induction failure or death without remission; HR from the Fine–Gray model. ***p < 0.001, ****p < 0.0001.

OS did not differ between GSN-high and GSN-low AML (n = 725, 261 deaths; HR 1.01, 95% CI 0.79–1.29; log-rank p = 0.94; Figure 2D). Across all 1,448 patients with survival data (518 deaths), GSN as a continuous variable was not associated with OS in univariable analysis or after adjustment for age and COG risk (Supplementary Table S3). GSN did not predict relapse either: among patients in complete remission after induction course 1 (n = 515, 226 relapses), the five-year cumulative incidence of relapse was 46.9% in GSN-high and 42.2% in GSN-low AML (HR 1.19, 95% CI 0.92–1.54; p = 0.18; Figure 2E).

### Differentially expressed genes between GSN-high and GSN-low AML

Of 14,443 genes tested, 421 were differentially expressed between GSN-high (n = 371) and GSN-low (n = 371) AML: 304 up-regulated (including GSN itself, log2FC 3.16, FDR 2.6 × 10^−214^) and 117 down-regulated (Figure 3A; Supplementary Data). With a less stringent cut-off (|log2FC| > 1), 900 genes were up- and 516 down-regulated. Up-regulated genes included monocyte–macrophage genes (CD163, LYZ, CSF1R, FCN1, CD14), S100A8 and S100A9, lysosomal and granule genes (GRN, NAGA, CTSZ), ITGAM, IL6R and PECAM1. Down-regulated genes included erythroid genes (HBA1, HBA2, HBB, HBZ, ALAS2). The 421 DEGs showed opposite expression patterns in GSN-high and GSN-low samples (Figure 3B).

**Figure 3.**
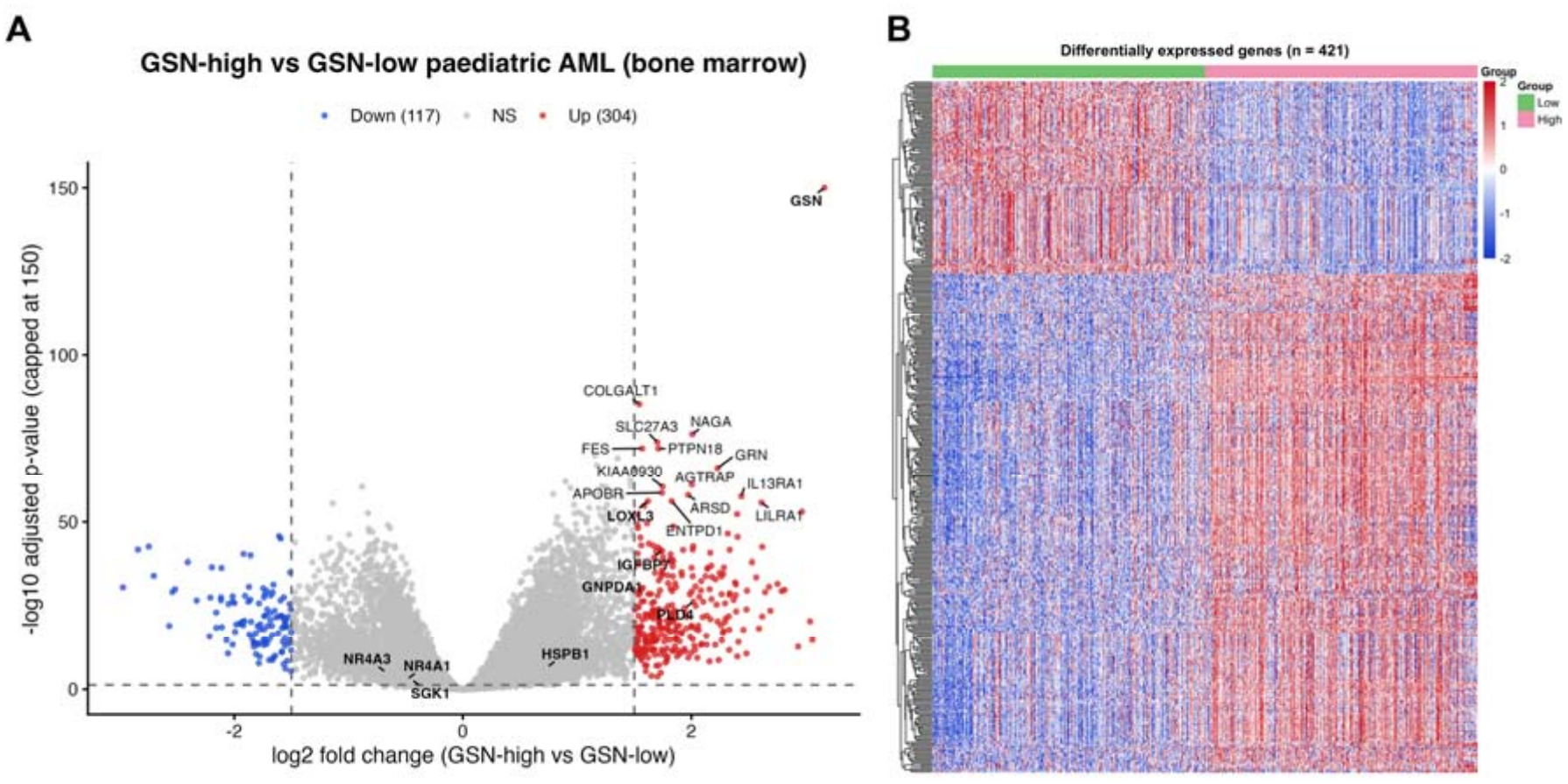
Differentially expressed genes between GSN-high and GSN-low paediatric AML. (A) Volcano plot of limma-voom results adjusted for trial protocol and library type (GSN-high, > Q75, n = 371 vs GSN-low, < Q25, n = 371; TARGET-AML diagnostic bone marrow). Red and blue points denote genes up- and down-regulated in GSN-high AML (|log2FC| > 1.5, FDR < 0.05; dashed lines); GSN and the validation genes are shown in bold; −log10 FDR is capped at 150. (B) Heatmap (row z-score of log2 CPM, protocol- and library-adjusted) of the 421 DEGs; columns are ordered GSN-low then GSN-high.

### GSN-high AML is enriched for phagocytic, lysosomal and granule programmes

In GSEA, the GO biological process most strongly enriched in GSN-high AML was phagocytosis (NES 2.49, FDR 8.0 × 10^−8^), together with phagocytic engulfment, the respiratory burst and NADP+ and acyl-CoA metabolism (Figure 4A). Antigen processing and presentation via MHC class II was also enriched (NES 2.08, FDR 0.003) but was not among the top terms. Cellular-component terms highlighted primary lysosome and azurophil, specific, tertiary and ficolin-1-rich granules (NES 2.68–2.79, FDR < 10^−8^), and molecular-function terms included carbohydrate binding, pattern-recognition receptor activity and immunoglobulin binding (Supplementary Figure S2). The leading Reactome pathway was neutrophil degranulation (NES 2.94, FDR 9.6 × 10^−9^), with DNA strand elongation, regulation of actin dynamics for phagocytic cup formation and Fcγ receptor-dependent phagocytosis (Figure 4B), and KEGG analysis identified Staphylococcus aureus infection, fatty acid elongation, DNA replication, carbon metabolism and lysosome biogenesis (Figure 4C). Gene sets enriched in GSN-low AML comprised mainly mRNA splicing and decay, ribosome and translation terms and the haemoglobin complex. ORA of the up-regulated DEGs confirmed response to bacterium (FDR 4.0 × 10^−15^), phagocytosis (FDR 1.9 × 10^−12^), myeloid leukocyte activation, regulation of the inflammatory response and cytokine production (Figure 4D); the down-regulated DEGs were enriched for erythrocyte development and oxygen transport.

**Figure 4.**
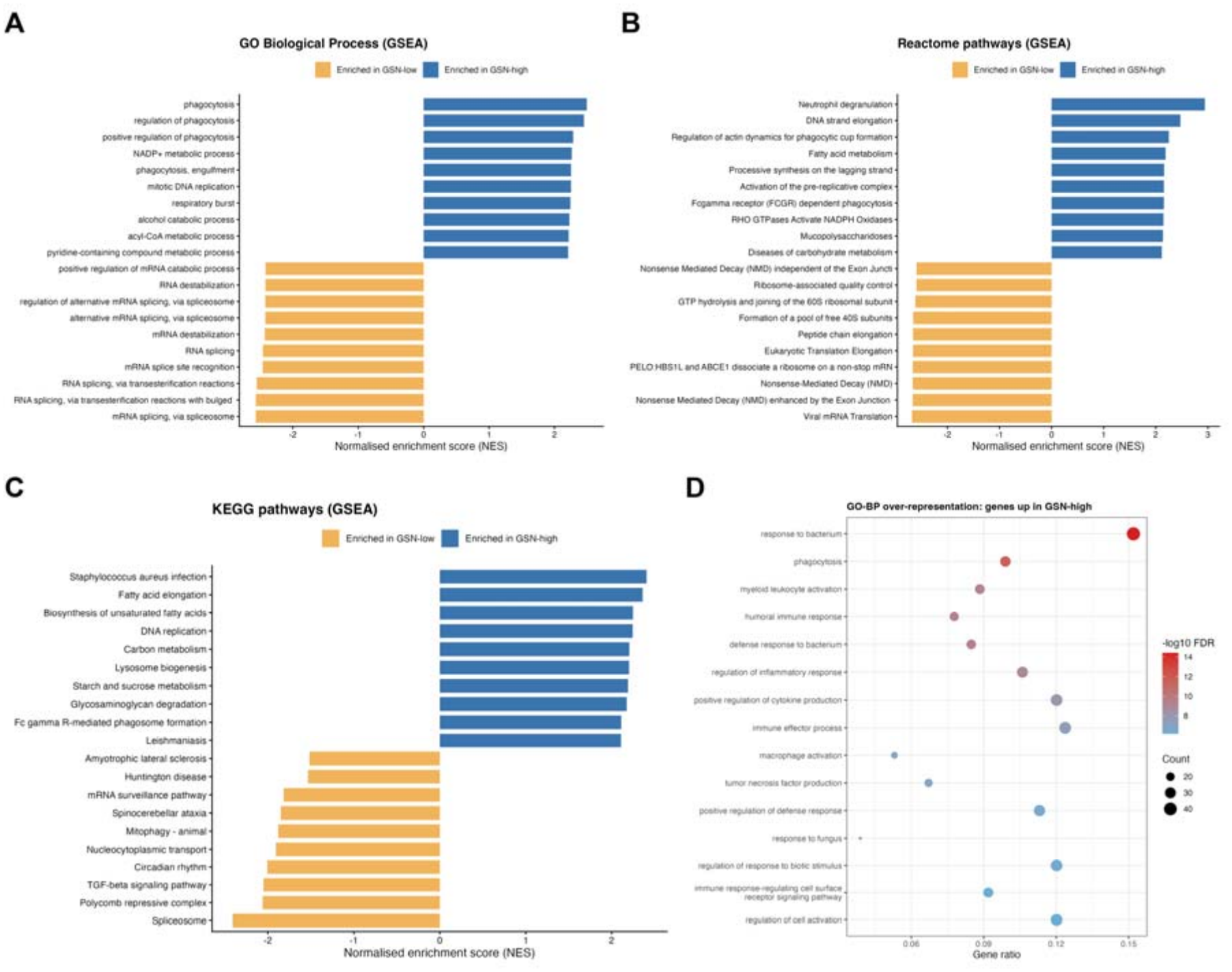
Functional enrichment of GSN-high paediatric AML. Gene-set enrichment analysis of genes ranked by the limma moderated t-statistic: top ten positively (blue, enriched in GSN-high) and negatively (orange, enriched in GSN-low) enriched (A) GO biological processes, (B) Reactome pathways and (C) KEGG pathways (all FDR < 0.05). (D) Over-representation analysis (GO biological process) of genes up-regulated in GSN-high AML; dot size indicates gene count and colour indicates −log10 FDR.

### GSN is co-expressed with LOXL3, IGFBP7 and PLD4

We next asked which genes follow GSN across all 1,482 AML samples. Ninety-six genes correlated strongly and positively with GSN (ρ > 0.5, FDR < 0.05) and 15 strongly and negatively (ρ < −0.5). The five closest correlates were ACTB, PTPN18, ARHGDIB, COLGALT1 and LOXL3 (ρ = 0.61–0.65). Of the genes up-regulated in GSN-high AML, 103 also correlated with GSN at ρ > 0.4. This group included three of the candidate genes from our exploratory analysis: LOXL3 (ρ = 0.61), IGFBP7 (ρ = 0.47) and PLD4 (ρ = 0.40). Two further candidates, GNPDA1 (ρ = 0.46) and HSPB1 (ρ = 0.33), followed GSN in the same direction but did not reach the fold-change threshold between GSN-high and GSN-low AML (Figure 5; Table 2). The candidates expected to vary inversely with GSN did not do so consistently: NR4A3 showed only a weak negative correlation (ρ = −0.15), and NR4A1 (ρ = −0.03) and SGK1 (ρ = 0.01) none. Accordingly, the five positively correlated genes clustered with GSN, whereas NR4A1, NR4A3 and SGK1 formed a separate, mutually correlated cluster (Figure 5A; Supplementary Figure S1).

**Figure 5.**
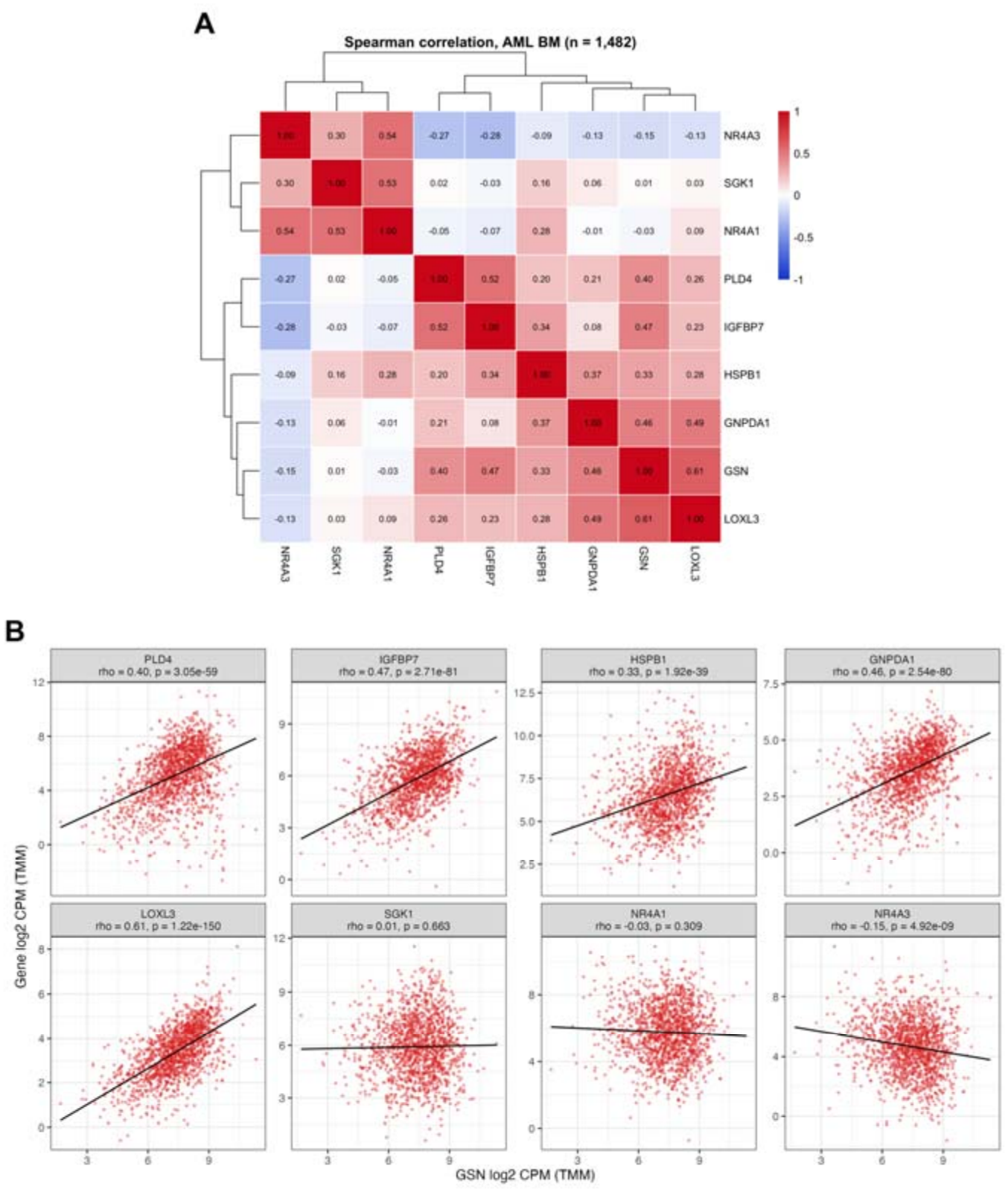
Genes correlated with GSN in paediatric AML bone marrow (TARGET-AML, n = 1,482). (A) Spearman correlation matrix of GSN and the eight validation genes, with hierarchical clustering. (B) Scatter plots of GSN against each validation gene (log2 CPM, protocol- and library-adjusted) with Spearman ρ and p.

**Table 2.** Summary of GSN-associated validation genes across analyses.

| **Gene** | **TARGET-AML log2FC, GSN-high vs low (FDR)** | **TARGET-AML ρ with GSN (p)** | **Patient qPCR ρ with cGSN (n = 23)** |
|---|---|---|---|
| LOXL3 | 1.62 (6.4e-57) | 0.61 (1.2e-150) | 0.49 |
| PLD4 | 2.02 (4.4e-27) | 0.40 (3.1e-59) | 0.74 |
| GNPDA1 | 1.29 (4.9e-31) | 0.46 (2.5e-80) | 0.63 |
| HSPB1 | 0.74 (1.8e-07) | 0.33 (1.9e-39) | 0.59 |
| IGFBP7 | 1.74 (4.8e-42) | 0.47 (2.7e-81) | 0.57 |
| NR4A3 | −0.68 (6.0e-06) | −0.15 (4.9e-09) | 0.54 |
| NR4A1 | −0.48 (6.6e-04) | −0.03 (0.31) | 0.53 |
| SGK1 | −0.44 (0.002) | 0.01 (0.66) | 0.47 |

TARGET-AML bone marrow: 1,482 AML samples. DEG threshold |log2FC| > 1.5 and FDR < 0.05, adjusted for trial protocol and library type. Patient correlations are Spearman ρ with cGSN in AML bone marrow.

### GSN-associated genes in AML versus control bone marrow

The two clusters also behaved differently when AML was compared with healthy bone marrow in TARGET-AML (Figure 6A). SGK1, NR4A1 and NR4A3 were markedly lower in AML. Among the genes co-expressed with GSN, IGFBP7 and HSPB1 were higher in AML, GNPDA1 was slightly lower, and PLD4 and LOXL3 did not differ. We then measured the eight genes by qPCR in bone marrow from our own cohort. None differed significantly between AML and control samples (Figure 6B), but all eight correlated positively with cGSN in the AML samples (Spearman ρ: PLD4 0.74, GNPDA1 0.63, HSPB1 0.59, IGFBP7 0.57, NR4A3 0.54, NR4A1 0.53, LOXL3 0.49, SGK1 0.47; n = 23; Table 2). Co-expression of GSN with LOXL3, PLD4, IGFBP7, GNPDA1 and HSPB1 was therefore seen in both cohorts, whereas the positive correlation of NR4A1, NR4A3 and SGK1 with cGSN was limited to our samples.

**Figure 6.**
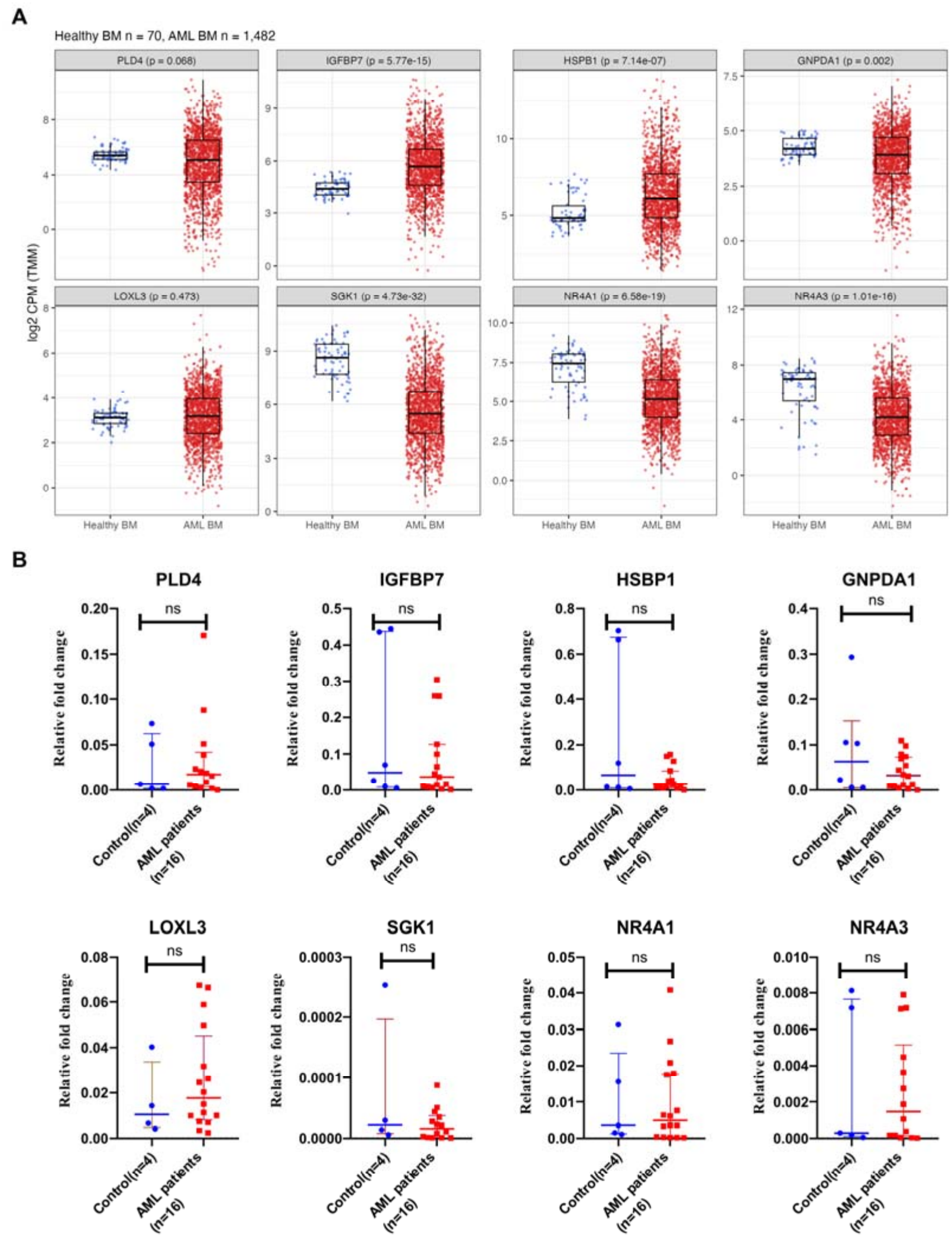
Validation of GSN-associated genes. (A) Expression (log2 CPM, library-adjusted) of the validation genes in healthy bone marrow (n = 70) and paediatric AML bone marrow (n = 1,482) from TARGET-AML (Mann–Whitney test). (B) Relative mRNA expression of the validation genes by qPCR in bone marrow from controls and children with AML; ns, not significant.

## Discussion

In this study, the two gelsolin isoforms changed in opposite directions in the bone marrow of children with AML: cGSN mRNA was about threefold higher and pGSN mRNA about 40-fold lower than in control marrow. To our knowledge, this is the first isoform-specific assessment of gelsolin transcripts in AML patients. In the larger TARGET-AML cohort, total GSN was also higher in AML than in healthy marrow, and high GSN marked a phagocytic, lysosomal and granule-rich transcriptional state. Neither isoform predicted survival, and total GSN predicted neither survival nor relapse.

The near loss of pGSN mRNA in leukaemic marrow is in line with the low plasma gelsolin reported in patients with AML, which falls further in early sepsis (17), and with the depletion of plasma gelsolin in other diseases (10, 27, 28). The two findings are not equivalent, however. Plasma gelsolin comes mainly from skeletal, cardiac and smooth muscle (29), so bone-marrow cells are unlikely to account for the circulating protein. Lower pGSN mRNA in AML marrow may instead reflect the replacement of normal marrow cells that transcribe this isoform by blasts. Paired measurement of marrow transcripts and plasma protein would be needed to test this.

Our data link GSN expression to myeloid maturation. Gelsolin increases 7- to 50-fold when phorbol ester turns U937 and HL-60 cells into macrophage-like cells, but not during vitamin D3-induced monocyte-like differentiation of U937 cells (30), and its over-expression induces differentiation of U937 cells (16). Consistent with this, GSN-high AML expressed monocyte–macrophage genes and was enriched for phagocytosis, lysosome and granule programmes, processes in which actin remodelling by gelsolin has a known role (8, 15). GSN-low AML, in contrast, expressed erythroid genes, and gelsolin is strongly down-regulated during avian erythroid differentiation (31). The higher expression in AML with t(8;21), inv(16) or KMT2A rearrangement may likewise reflect the granulocytic or monocytic maturation common in these subtypes. Because monocytic AML is more resistant to venetoclax plus azacitidine (32), it would be worth testing whether GSN identifies such leukaemias in children.

This association with maturation did not translate into prognosis. GSN was lowest in high-risk AML and highest in core-binding-factor AML, yet OS and relapse did not differ between GSN-high and GSN-low patients, and GSN was not associated with OS after adjustment for age and COG risk. Our qPCR cohort, with 62 deaths among 86 patients, gave the same result for both isoforms. GSN therefore appears to be a marker of differentiation state rather than of outcome under intensive chemotherapy.

The genes co-expressed with GSN fit this picture. IGFBP7 induces differentiation and increases the chemosensitivity of AML cells (33), and sensitises a subset of non-APL AML to retinoic acid (34). PLD4 is an endolysosomal exonuclease that degrades TLR9 ligands (35), in keeping with the lysosomal signature of GSN-high AML. HSPB1 belongs to the small heat-shock proteins that remodel actin filaments (36), and GNPDA1 links amino-sugar metabolism to ammonium metabolism in cancer (37). LOXL3, one of the closest correlates of GSN, cross-links collagen and elastin and interacts with SNAIL in solid tumours (38); its role in AML remains to be defined. SGK1, NR4A1 and NR4A3 behaved differently: in TARGET-AML they were suppressed in AML but not, or only weakly, associated with GSN. Down-regulation of NR4A1 and NR4A3 is common in AML blasts irrespective of karyotype, and loss of both genes causes AML in mice (39). SGK1 is a stress-responsive kinase (40), and expression of all three genes may change with sample handling. Their positive correlation with cGSN in our small qPCR series therefore needs confirmation.

Our study has limitations. It was retrospective, and cGSN levels overlapped between AML and control samples. Controls were children with solid tumours rather than healthy donors. The candidate genes were measured in only a few marrow samples. RNA-seq measured total GSN, so TARGET-AML could not confirm the opposite changes of the two isoforms, and bulk profiles cannot separate expression in blasts from that in residual normal cells. Risk was classified by ELN 2017 in our cohort and by COG criteria in TARGET-AML, so the risk groups are not directly comparable. Finally, we measured mRNA rather than protein, and the associations are correlative. Isoform-specific knockdown in AML cells, with assessment of differentiation and phagocytosis, is needed to establish function.

In conclusion, paediatric AML shows reciprocal dysregulation of gelsolin isoforms, with higher cytoplasmic and markedly lower plasma gelsolin mRNA. High GSN expression identifies AML with a mature myeloid, phagocytic and lysosomal transcriptional programme and is accompanied by co-expression of LOXL3, IGFBP7, PLD4, GNPDA1 and HSPB1. GSN is not an independent prognostic marker, but it may help to define leukaemic differentiation states and deserves functional study.

## Declarations

### Ethics approval and consent

Approved by the Institute Ethics Committee for Postgraduate Research, AIIMS, New Delhi (AIIMSA00962/21.03.2024). Informed consent was obtained from caregivers, and assent from children older than 7 years.

### Data availability

TARGET-AML data are available from the NCI Genomic Data Commons. Analysis code and derived results are available from the corresponding author on request.

### Author contributions

K.D.R. analysed the data and drafted the manuscript. R.R.K. performed experiments and reviewed the manuscript. N.J. designed the experiments and conducted the validation experiments. J.K.P., S.K., R.D., A.C. and S.B. reviewed the manuscript. A.S. and K.P. provided resources, acquired funding and reviewed the manuscript. K.D.R., R.R.K. and N.J. contributed equally to this work. All authors read and approved the final manuscript and agree to be accountable for all aspects of the work.

---

**Supplementary Figure S1.**
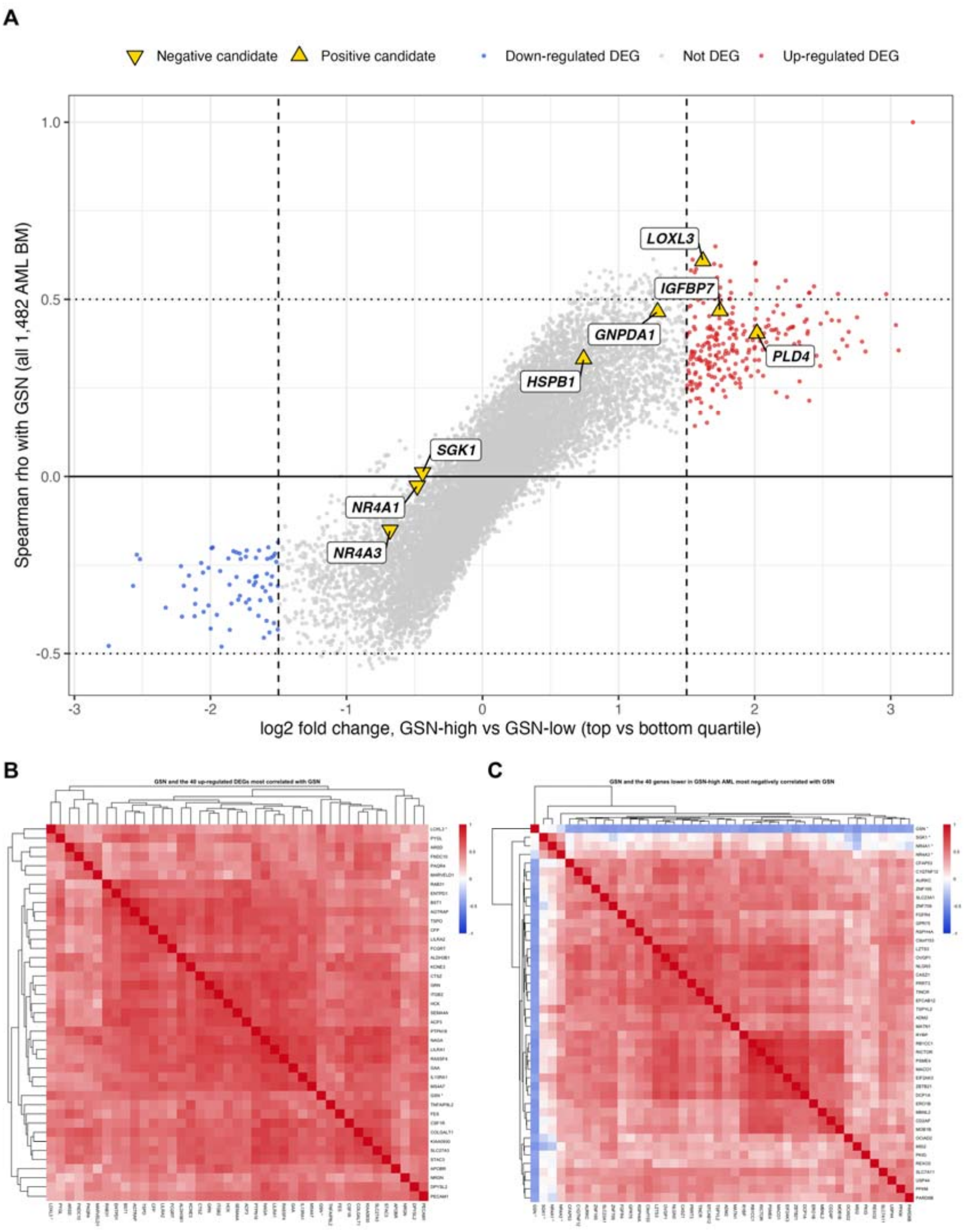
Position of the validation genes in paediatric AML bone marrow (TARGET-AML, n = 1,482). (A) Log2 fold change (GSN-high vs GSN-low quartile, limma-voom) plotted against Spearman correlation with GSN across all samples; red and blue, up- and down-regulated DEGs (|log2FC| > 1.5, FDR < 0.05); triangles, the eight validation genes. (B) Spearman correlation matrix, hierarchically clustered, of GSN with the 40 up-regulated DEGs most correlated with GSN. (C) Correlation matrix of GSN with the 40 genes lower in GSN-high AML (log2FC < −1, nominal p < 0.05) most negatively correlated with GSN, plus NR4A1, NR4A3 and SGK1. Asterisks mark GSN and the validation genes.

**Supplementary Figure S2.**
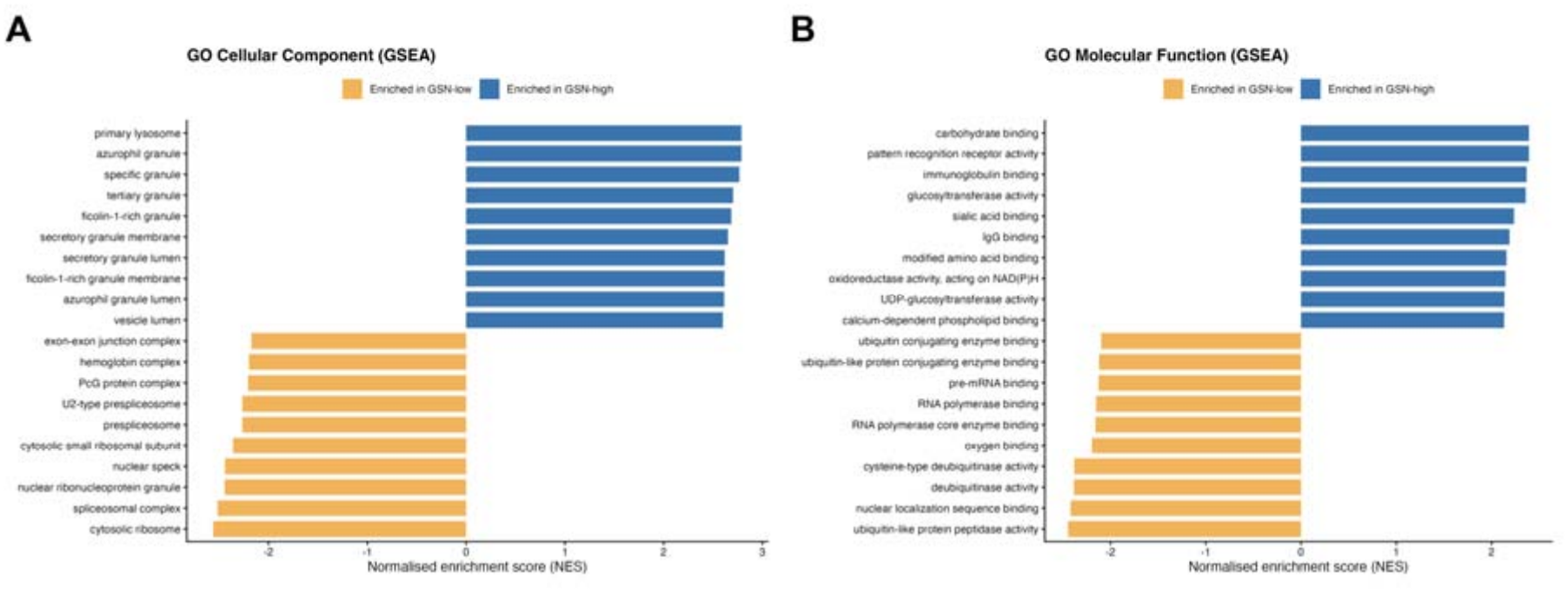
GSEA of GSN-high vs GSN-low paediatric AML (TARGET-AML bone marrow): (A) GO cellular component and (B) GO molecular function (FDR < 0.05).

## Supplementary tables

**Supplementary Table S1.** Correlation of cGSN and pGSN mRNA expression with baseline clinical parameters (Spearman).

| **Variable** | **cGSN ρ** | **cGSN p** | **pGSN ρ** | **pGSN p** |
|---|---|---|---|---|
| Bone-marrow blasts (%) | 0.035 | 0.746 | −0.020 | 0.858 |
| Haemoglobin | −0.048 | 0.662 | 0.005 | 0.965 |
| Platelet count | 0.015 | 0.894 | 0.061 | 0.579 |
| Total leucocyte count | 0.108 | 0.321 | 0.109 | 0.316 |

Spearman correlation of relative expression with baseline values in the 86 patients with clinical data.

**Supplementary Table S2.**
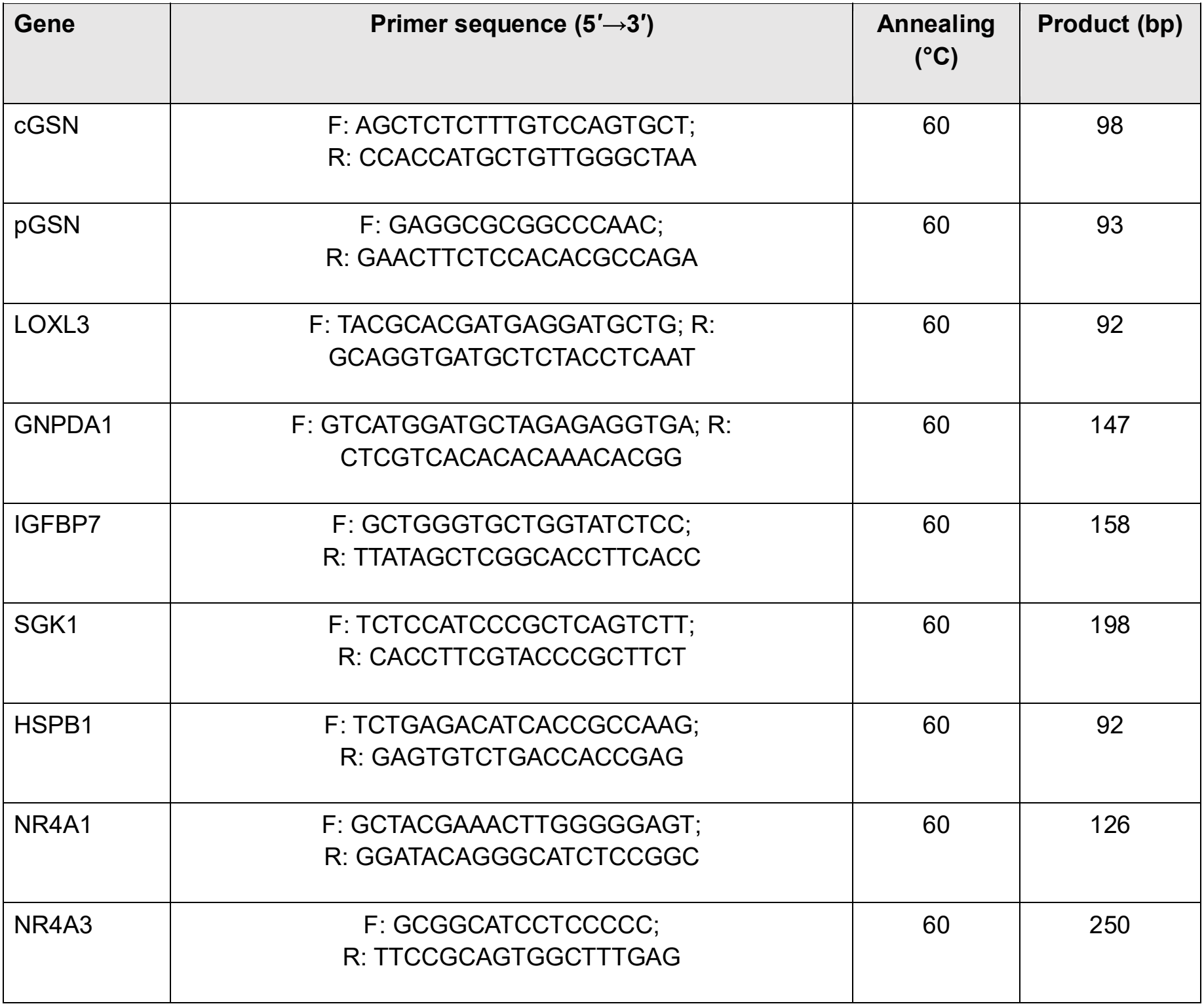
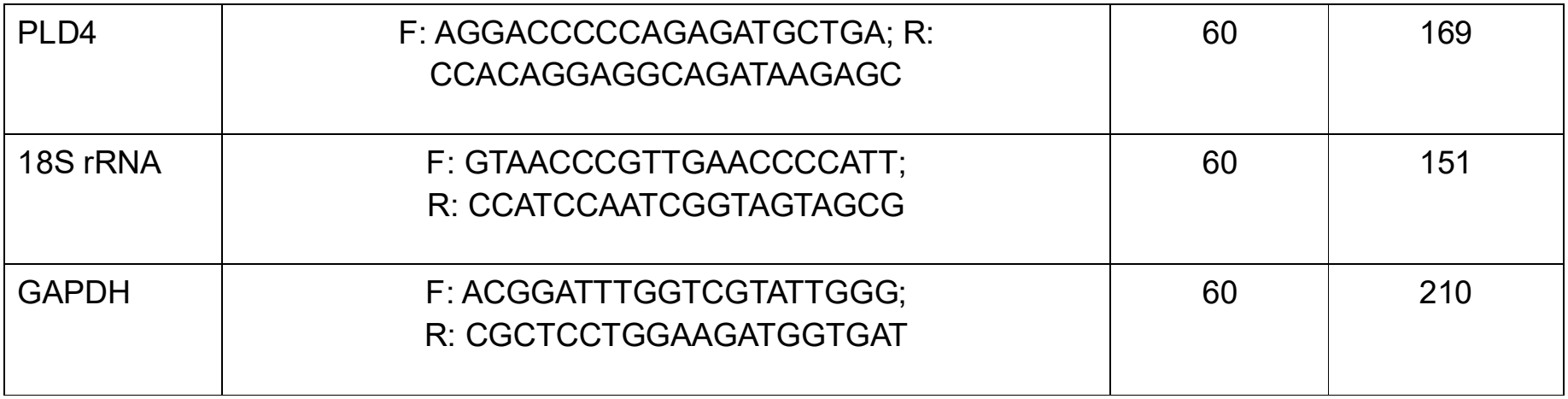
Primers used for qPCR.

**Supplementary Table S3.** Cox proportional-hazards analysis of overall survival in paediatric TARGET-AML.

| **Model** | **n** | **Events** | **HR (95% CI)** | **p** |
|---|---|---|---|---|
| GSN continuous (per log2 TPM), univariable | 1,448 | 518 | 1.01 (0.95–1.07) | 0.842 |
| GSN continuous, adjusted for age | 1,448 | 518 | 1.01 (0.95–1.07) | 0.840 |
| GSN continuous, adjusted for age + COG risk | 1,419 | 508 | 1.05 (0.98–1.13) | 0.135 |
| PLD4 continuous, univariable | 1,448 | 518 | 0.98 (0.94–1.03) | 0.446 |
| IGFBP7 continuous, univariable | 1,448 | 518 | 1.06 (1.00–1.13) | 0.050 |
| HSPB1 continuous, univariable | 1,448 | 518 | 1.07 (1.02–1.13) | 0.010 |
| GNPDA1 continuous, univariable | 1,448 | 518 | 1.01 (0.95–1.09) | 0.690 |
| LOXL3 continuous, univariable | 1,448 | 518 | 0.91 (0.84–0.98) | 0.010 |
| SGK1 continuous, univariable | 1,448 | 518 | 0.97 (0.93–1.02) | 0.301 |
| NR4A1 continuous, univariable | 1,448 | 518 | 0.93 (0.88–0.98) | 0.007 |
| NR4A3 continuous, univariable | 1,448 | 518 | 0.95 (0.90–1.00) | 0.033 |

HR per log2(TPM + 1) unit for GSN and per log2 CPM (protocol- and library-adjusted) for the other genes. The model adjusted for COG risk is stratified by trial protocol and restricted to patients with a COG risk group. After Benjamini–Hochberg correction across the eight genes, HSPB1, LOXL3 and NR4A1 remained significant (FDR 0.027 each).

